# Longitudinal tracking of SARS-CoV-2 seroconversion in a patient cohort with a new single molecule quantification technology

**DOI:** 10.64898/2026.12.14.772895

**Authors:** Daniel J. S. Egan, Guy Kiddle, Rebecca B. Morse, Lourdes Ceron Gutierrez, Olga Sokolova, John Bradley, Kenneth G.C. Smith, The CITIID-NIHR Bioresource COVID-19 Collaboration, Rainer Doffinger, Andrew J. Thompson, Ravindra K. Gupta

**Author notes:** These authors contributed equally to this work (Daniel J. S. Egan, Guy Kiddle).

## Abstract

SARS-CoV-2 is endemic and high-resolution anti-N assays have emerged as gold standard tests for epidemiological serosurveys and for accurately mapping breakthrough infections. In this study, we developed a novel single molecule detection assay using SMi Systems’ benchtop protein array platform. With this test we quantified serum IgG responses to SARS-CoV-2 nucleocapsid protein in a cohort of vaccinated community-dwelling older adults. Dilutions of WHO 1^st^ International Standard Reference Panel yielded a LoB of 0.006 BAU mL^-1^, a LoD of 0.008 BAU ml^-1^, a LLoQ of 0.016 BAU mL^-1^, and a maximum measured signal at 76 BAU mL^-1^ (> 4.0 logs dynamic range) that was limited by the WHO mAb titre rather than the achievable signal amplitude. When the same samples were tested on the Luminex xMAP platform a strong hook effect was seen above 0.76 BAU mL^-1^, limiting utility at higher titres, and dynamic range to 1.8 logs. 132 patient samples were subsequently tested on both platforms. Both assays showed similar trends in serological responses at lower titres, but signal saturation in the Luminex test in 17.6.% of samples limited its quantifiable range. The data demonstrate the utility of SMi’s single molecule platform in achieving highly sensitive quantification of serum antibodies across a wide dynamic range. This new platform allows for diagnostic serological testing using substantially smaller sample volumes and has potential applications for detection of analytes which are relatively dilute in clinical samples. The wider dynamic range may allow for greater test resolution at a single dilution point, allowing researchers to better stratify and explore subgroups across this increased range. Applications range from screening large numbers of sera samples for an array of different antibodies to screening single individuals over a range of time points to evaluate antibody dynamics.

## INTRODUCTION

Severe acute respiratory syndrome coronavirus-2 (SARS-CoV-2) was first reported in December 2019 and later declared a Public Health Emergency of International Concern by the World Health Organisation (WHO; McNicholas 2023). During the first year of the pandemic, assays were rapidly developed, with lateral flow devices (LFD) and reverse transcription polymerase chain reaction (RT-PCR) becoming gold standards for case reporting and national surveillance programs (Jayakody et al., 2021).

SARS-CoV-2 since became endemic, with some patients continuing to suffer health consequences despite successful vaccination campaigns^1–5^. With most vaccines targeting the SARS-CoV-2 spike (S) protein, serological anti-spike protein IgG tests have become important for characterising vaccine efficacy. For mapping infection trends and confirming past viral exposure, nucleocapsid protein (N) IgG tests are often used instead, as these detect the immune response to viral exposure^6–15^. This can be particularly important when understanding the immune response in aging populations that possess unique immune profiles and vaccination schedules but remain at high risk of serious adverse clinical outcomes^16–19^.

To address this need, we have developed a sensitive digital ELISA assay using a new technology from SMi Systems. It is an automated benchtop platform with high throughput, multiplexed, single-molecule imaging (SMI) capabilities for direct detection and quantification of analytes in a 96-well microtiter plate format (**Figure 1**). Serum samples for the study were collected as part of an ongoing cohort investigation into the immune profile of older adults following seasonal vaccinations to common respiratory pathogens, including SARS-CoV-2, influenza and respiratory syncytial virus (RSV).

**Figure 1.**
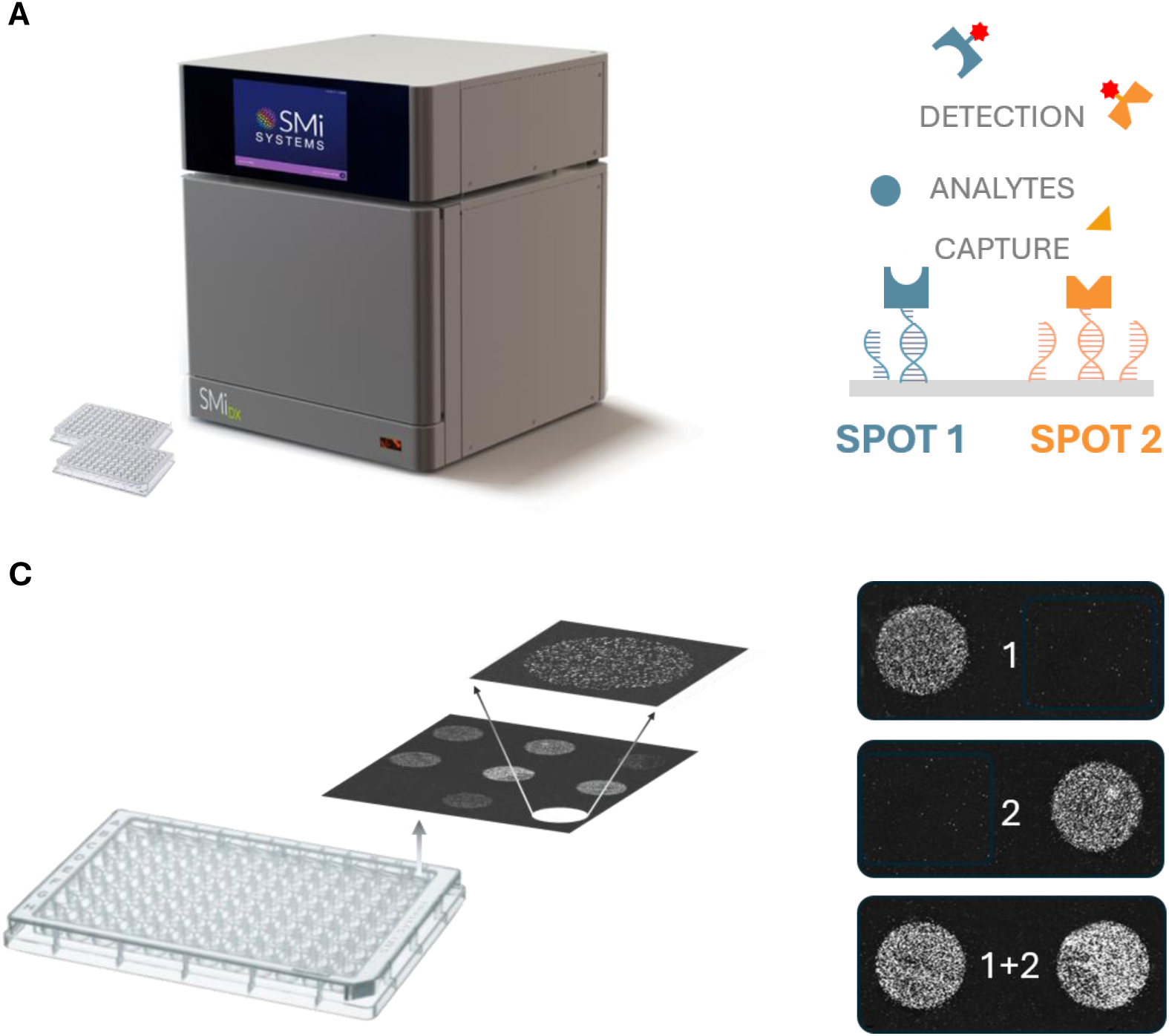
SMi’s platform. (**1A**) SMi’s automated benchtop platform for high-throughput single molecule detection and quantification. (**1B**) SMi uses printed microarrays to enable multiplexed testing in the same sample. In the current study three replicate spots of the microarray were used in a fluorescence-linked immunosorbent assay format where the His-tagged nucleocapsid protein was bound to the analytical surface to capture anti-N serum analyte, followed by detection with a fluorescently labelled anti-IgG monoclinal detection antibody. Other spots within the microarray were used for internal controls. (**1C**) SMi’s platform automates detection of analytes in samples loaded onto SMi’s proprietary 96-well plate by simultaneously imaging the single molecules located within designated spots of microarrays printed in every well. (**1D**) SMi’s use of specific tags in each spot of the microarray allow different analytes to be detected from the same sample and assays to be quickly developed.

Here we describe the single molecule detection and quantification of anti-N IgG antibodies in patient serum samples and WHO reference standards and compare the results to a Luminex xMAP assay that uses the same reagents.

## METHODS

### Study design & participants

Serum was collected from 44 older adults in the outpatient setting who received a COVID-19 vaccine during the 2025 autumn vaccination season. Participants were sampled approximately 6 weeks post-vaccination following a booster dose in spring 2025 (T0), immediately pre-vaccination in autumn 2025 (T1), and 4 - 6 weeks after the autumn 2025 vaccination (T2). There was a median interval between T0 and T2 of 182 days (IQR 174 - 190), and a median of 44 (IQR 39 - 53) days between T1 and T2. Relevant clinical data along with pre- and post-vaccination biological samples were provided according to the study protocol. Participants were enrolled in the National Institute for Health Research BioResearch (NBR) Centre study 118 and consent was obtained for all participants. The study was approved by the East of England Cambridge Central Research Ethics Committee (17 / EE / 0025) on 28 April 2020. Serum was collected in clotting activator-containing rapid serum tubes (04.1935.001; Sarstedt AG & Co. KG, Nümbrecht, Germany), centrifuged and aliquoted before freezing and long-term storage at -80°C. Samples were heat inactivated at 56°C for 30 minutes prior to use in downstream assays.

### Measurement of anti-N IgG with SMi

SARS-CoV-2 nucleocapsid specific Ig antibody levels in contrived and participant serum samples were quantitatively measured using an anti-nucleocapsid (N) IgG serology assay developed on SMi’s single molecule platform for the current study. Briefly, SMi’s custom 96-well microtiter plate (SMi Systems, Newmarket, UK) was loaded with his-tagged SARS-CoV-2 N protein (P-301-100, Icosagen AS, Tartu, Estonia) using Ni-NTA and washed 3X in 100µl phosphate buffered saline (PBS (mM); 13 NaCl, 2.7 KCl, 10 Na HPO, 1.8 KH PO, pH 7.4) + 0.05% Tween-20. Diluted serum samples, calibrants, and controls were added to designated wells and incubated for 16 hrs, 21°C, shaking at 400 rpm. After a further 3X washes in PBS-Tween, 100 µl anti-human IgG specific monoclonal antibody conjugated to 500 ng ml^-1^ DyLight® 650 (I-1000; Leinco Technologies; Fenton, MO, USA) diluted in PBS + 1% bovine serum albumin (BSA; Thermo Fisher Scientific, Waltham, MA, USA) was used for detection by incubating for 1 hr, 21°C, with continuous shaking at 400 rpm. Wells were washed a further 3X in PBS-Tween and placed in SMi’s instrumentation for automated imaging and analysis of single molecules. Sample binding was reported as single molecule counts.

### Measurement of anti-N IgG with xMAP

Using an established Luminex-based SARS-CoV-2 IgG binding assay, serum IgG levels of multiple SARS-CoV-2 antigens were measured, including ancestral spike protein (S) with the D614G mutation and receptor-bind domain (RBD), Omicron variant S and RBD, and N protein were measured as described previously^20^. Briefly, recombinant SARS-CoV-2 proteins were covalently coupled to distinct carboxylated bead sets (MagPlex; Luminex Corporation, Austin, TX, USA) which were incubated on a horizontal shaker with participant sera at 1:100 dilution for 1 hr, room temperature, in the dark. Following low speed centrifugation, the supernatant was removed, and beads washed 3X with 10 mM PBS + 0.05% Tween 20 before being incubated for 30 minutes with a PE-labelled anti-human IgG Fc antibody (I-127; Leinco Technologies). Following a further 1X wash in PBS-Tween, beads were resuspended in 100 ul PBS-Tween and analysed on an xMAP analyzer (Luminex) using the integrated instrument control and data analysis software xPONENT V31. Sample binding was reported as Mean Fluorescence Intensity (MFI).

### Calibration and controls

To assess the sensitivity, linearity & quantifiable range of the SMi anti-N IgG serological assay for human anti-N Ig, 10-fold serial dilutions (10^-6^ to 10^-12^ g mL^-1^) of a commercial anti-SARS-CoV-2 N monoclonal antibody (mAb; ABK79-E11, Abcam, Cambridge, UK). The apparent affinity of this interaction was measured as follows:

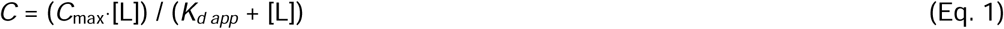

where *C* is bound molecule, *C*_max_ is maximum binding at equilibrium, *K_d.app_* is the apparent equilibrium dissociation constant (distinguishable from a true *K*_d_ as the assay contains multiple molecular interactions), and [L] is the free concentration of molecules. This mAb was tested alongside 10-fold serial dilutions of five panel members (WHO 21/126, 21/128, 21/296, 21/300, 21/312) from the WHO First International Reference Panel for antibodies to SARS-CoV-2 (NIBSC code: 22/270; National Institute for Biological Standards and Control, Potters Bar, UK). All the samples were diluted in heat-inactivated foetal bovine serum (FBS; Thermo Fisher Scientific), which was also used as a negative control.

Eight pre-pandemic sera from healthy donors were run on the Luminex platform to determine a negative test threshold, which was defined as the mean MFI value +3 SD. Pre-pandemic sera were not analysed on the SMi platform, and instead a negative cutoff was derived from samples containing only FBS and assay diluent, and a similar +3 SD negative cutoff.

The following parameters were derived from WHO standards on both SMi and Luminex platforms:

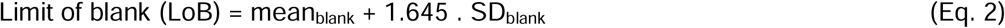

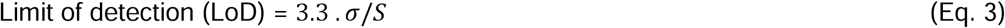

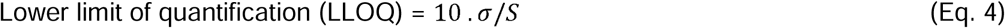

where mean is the either the number of single molecule counts or MFI, SD = standard deviation, σ is the standard deviation of the response, and S is the slope of the calibration curve.

### Replicate quality control and signal-to-noise

Samples run on the SMi platform were read from three distinct microarray spots located within each of the individual sample wells of the 96-well microtiter plate. Samples on the Luminex platform were single measurements. Six of 132 wells on the SMi platform had a coefficient of variation which exceeded 100% across the three imaging zones, indicating a low signal-to-noise ratio. This was due to low overall signal in these wells, which fell below the assay LoD. These wells were noted to be negative samples, corroborated by the Luminex assay. An equivalent signal-to-noise comparison could not be applied to the Luminex platform.

### Definition of infection within study timeframe

As no confirmatory testing was available to detect the presence of recent infection, SARS-CoV-2 infection was defined by the change in anti-N IgG within each participant across sequential timepoints, above an empirical threshold derived from the same cohort in the T1 - T2 post-vaccination interval. This 6-week interval was used to derive a null estimate of the average waning of antibody response in the absence of recent infection. Samples below the assay limit of detection or deemed to be likely due to infection in this window (4-fold increase in anti-N IgG across both assays between T1 - T2) were excluded from this calculation. This null was used to estimate an assay-specific threshold for likely infection during the T0 - T1 window as the median null value, scaled to the wider timing interval, plus 3 median absolute deviations (MAD) of this median. MAD was chosen as a more robust measure of data dispersion than SD as it is less affected by outliers. Measurements above this platform-specific threshold were classified as positive result for that platform, while measurements below this threshold were classified as being negative for a SARS-CoV-2 infection. Agreement between assay results is reported as positive percent agreement (PPA) and negative percent agreement (NPA), with Cohen’s kappa to further quantify the level of agreement between assays.

### Corroboration of infection with other antibody responses

Over the T0 - T1 interval, during which no participants received SARS-CoV-2 vaccine doses, the SARS-CoV-2 Omicron RBD specific IgG level and Spike specific IgG level were used to independently corroborate infections detected by rising anti-N IgG titres. A rise in anti-Omicron RBD IgG was deemed to corroborate anti-N IgG-defined infection when it exceeded the median signal + 2 MAD for this antigen over this same interval, to robustly identify infections against a background of waning serum antibody. These data were collected using Luminex xMAP and the same experimental conditions as those described above for the N protein assay.

## RESULTS

### Study cohort

The study cohort (*n* = 44 individuals contributing *n* = 132 samples across 3 timepoints) had a median age of 85 years (IQR 76 - 88) and 40% of participants were female. Overall SARS-CoV-2 vaccine coverage in this group was exceptionally high and regular, with a median of 11 (IQR 9 - 11) vaccines received per participant since 2020 and most participants receiving vaccines twice yearly. Primary vaccine series comprised the mRNA Comirnaty BNT162b2 vaccine (Pfizer-BioNTech) for *n* = 28 participants, and *n* = 16 participants for the adenovirus-based AZD1222 / ChAdOx1 nCoV-19 (AstraZeneca-Oxford) vaccine (**Supplementary Table 1**). While there was an age disparity between these two groups (median age 87 and 75 years respectively), this reflected national vaccination policy at the time of administration, and these groups have previously been shown to have similar humoral immune responses and clinical outcomes^17^. 26 of 44 participants (59%) had reported at least 1 episode of positive COVID-19 lateral flow test (LFT) or nucleic acid amplification test (NAAT) in the 2 years prior to this study window. Relevant medical conditions of study participants are outlined in **Supplementary Table 2**.

### SMi assay characterisation

The sensitivity and quantitative range for SMi’s anti-N Ig assay was initially assessed using a 10-fold serial dilution of human monoclonal anti-SARS-CoV-2 N protein antibody (10^-15^ - 10^-5^ g ml^-1^) in buffer. This yielded an apparent affinity of 3.4 ng mL^-1^ (23 pM) and Hill slope of 1.2, consistent with the values expected for a high affinity sandwich assay (**Figure 2A**).

Having established that a concentration-dependent trend could be observed in buffer, a WHO standard reference panel from human serum (0.001 - 76 BAU ml^-1^ anti-N antibody) was tested using the same method. When the analyses of all five WHO panel members were averaged, LoB = 35 counts (0.006 BAU mL^-1^), LoD = 45 counts (0.008 BAU mL^-1^), and LLOQ = 88 counts (0.016 BAU mL^-1^). The highest signal of 706,893 counts (76 BAU mL^-1^; WHO 21/300) was bound by the maximum titre available rather and an upper limit of quantification could not be calculated (**Figure 3**). Dynamic range from LoD to the upper limit was 4.0 logs.

**Figure 3.**
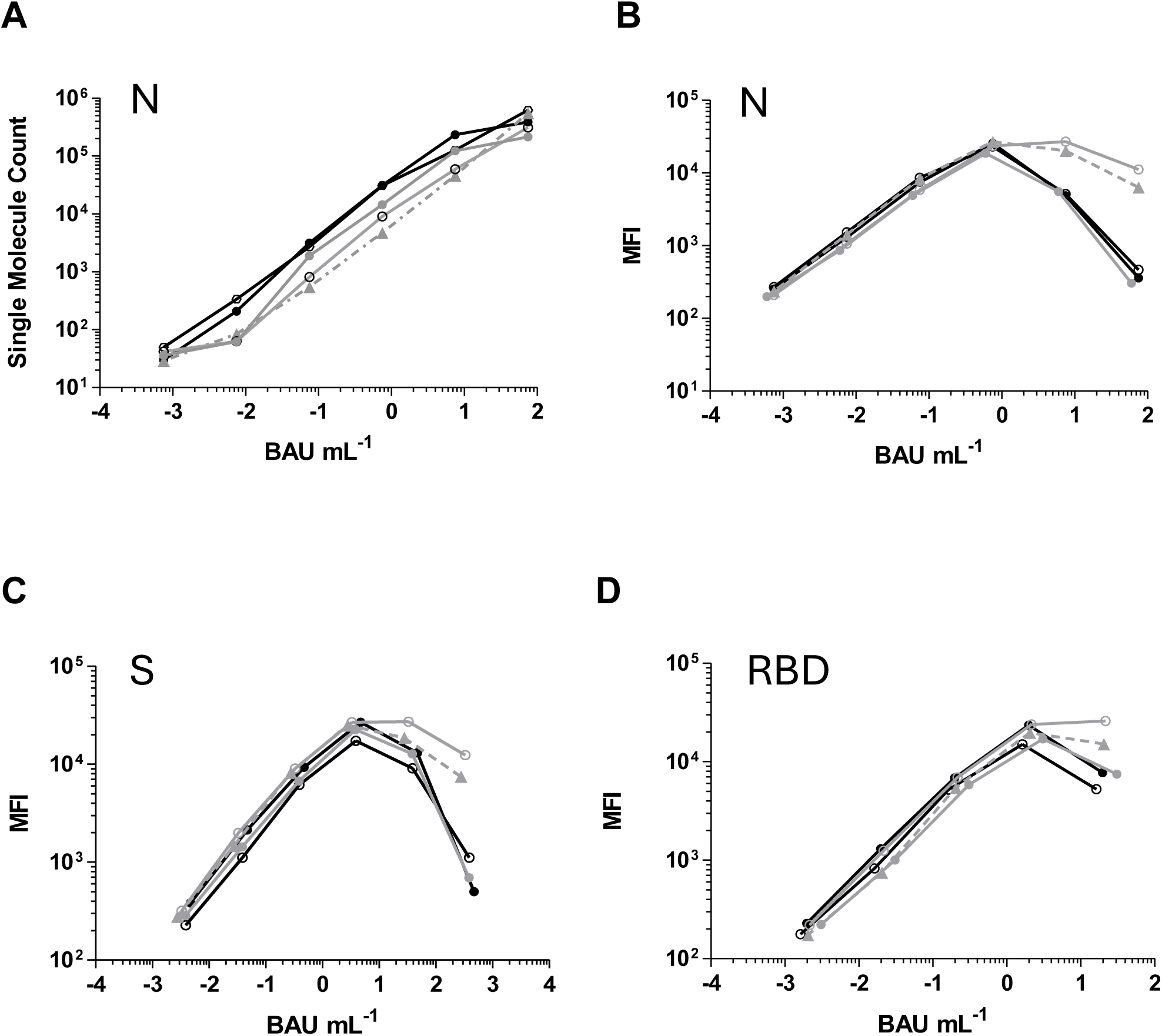
Signal versus anti-N antibody concentration for serially dilutions of the five member sera of the NIBSC WHO Reference Panel 22/270 on the SMi (**3A**) and Luminex (**3B**) platforms. Single molecule signals measured on SMi’s platform demonstrate a wider dynamic range when compared to the Luminex assay (MFI) which had a profound hook effect at higher concentrations. S-protein (**3C**) and RBD (**3D**) showed a similar hook on the Luminex platform.

Having established these boundaries, three patient serum samples were tested at a range of dilutions to determine the optimum for the larger patient sample set. The negative control yielded a LoB = 88 counts, with all three patient samples having signals above this (**Figure 2B**). Two of the samples had higher antibody titres based on historic evidence and their signals were above the LoB even at the highest dilution of 10^5^. The third sample was considered to have had no prior infection but showed a clear signal at the 10-fold and 100-fold dilutions (**Figure 2B**).

These results demonstrated the ability of SMi’s assay to quantify antibodies in both buffer and serum, and that a 1000-fold dilution of patient serum was suitable for subsequent analysis of the larger cohort of samples.

### Luminex assay characterisation

As the Luminex assay was already used in clinical practice only the WHO reference standards were tested to enable a direct comparison with SMi’s assay. Serial dilutions of the five WHO panel members gave an average LoB = 188 MFI (0.007 BAU mL^-1^), LOD = 304 MFI (0.011 BAU mL^-1^) and LLOQ = 668 MFI (0.025 BAU mL^-1^). There was linearity at higher dilutions, but a marked hook effect at the two lowest dilutions (7.6 and 76 BAU mL^-1^) limited quantification to a maximum of 0.76 BAU mL^-1^ (**Figure 3B**). Dynamic range from LoD to the upper limit was 1.8 logs. The same hook was also seen for S and RBD proteins (**Figures 3C** & **3D**).

These results show that at the lower antibody titres the Luminex assay could accurately quantify anti-N, S and RBD antibody, but lost linearity in the upper range.

### Assay characteristics on patient samples

The assays were later run on the larger number of patient samples. Both SMi and Luminex anti-N Ig assays were used to screen serum samples from *n* = 44 healthy participants across three time points. All 132 samples generated detectable signals in both assay formats.

For SMi’s assay 12 wells were used to calculate the negative cutoff = 236 counts (mean + 3SD; 28, 31, 38, 39, 44, 53, 63, 63, 72, 80, 157, 206 counts). SMi fully resolved differences between all samples and had a highest measured value of 643,767 counts that did not reach a ceiling (**Figure 4**). This was consistent with the data form the WHO reference panel, where the highest measured count was 706,893, allowing for a greater discrimination of humoral responses between individuals and study timepoints than the Luminex assay.

**Figure 4.**
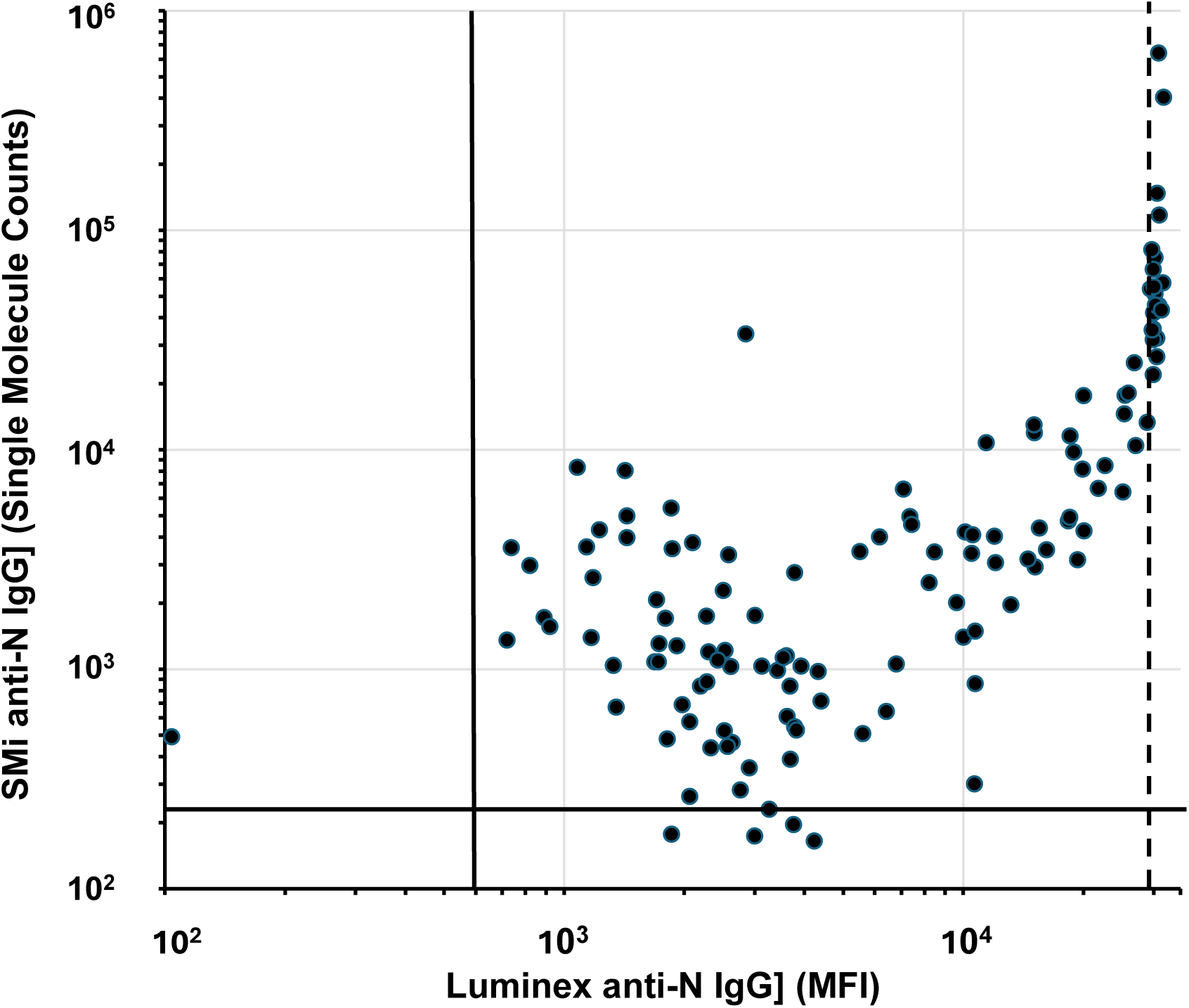
Detection of anti-N IgG from 132 serum samples (44 participants) assayed with the SMi platform and Luminex xMAP. Black lines show the negative cutoff values for SMi (horizontal) and Luminex (vertical). The dashed line represents where Luminex signals have saturated. Note that patient samples were diluted SMi = 1000X, Luminex = 100X for this analysis.

The Luminex anti-N assay had a negative test threshold of 606 MFI (mean + 3SD; 113, 120, 133, 141, 168, 301, 344, 455 MFI) and a highest measured value of 31,785 MFI which represented the upper ceiling (**Figure 4**). All samples with sera containing anti-N IgG above this value were classified as coming from individuals with a history of prior SARS-CoV-2 infection. Signals for S antigen were also saturated, reflecting the substantial SARS-CoV-2 infection and vaccine history of the study participants.

These data show that both assays had similar sensitivities for samples with low serum antibody levels, but SMi’s assay could quantify the signal amplitude (3.4 logs, ceiling not met) over a larger dynamic range than the Luminex assay (1.7 logs).

### Detection of SARS-CoV-2 infections in T0 - T1 interval

**Figure 5** shows representative examples of measurements using both the SMi and Luminex platforms across all three time points. Using data such as these, SARS-CoV-2 infections in the T0 - T1 window were inferred from increases in anti-N IgG titres above empirically derived thresholds based on an intra-cohort null comparator to estimate antibody decay between T1 - T2. The thresholds were determined to be a 1.6-fold change for Luminex and a 4.5-fold change for SMi. Luminex identified five infections during the T0 - T1 study period, of which SMi identified four – the single difference was due to the wider null and threshold cutoff assigned to the assay in this instance. Overall agreement between assays was good, with an 80% PPA (95% CI: 28.4 - 99.5), 100% NPA (CI: 90 - 100), and Coehn’s kappa of 0.875.

**Figure 5.**
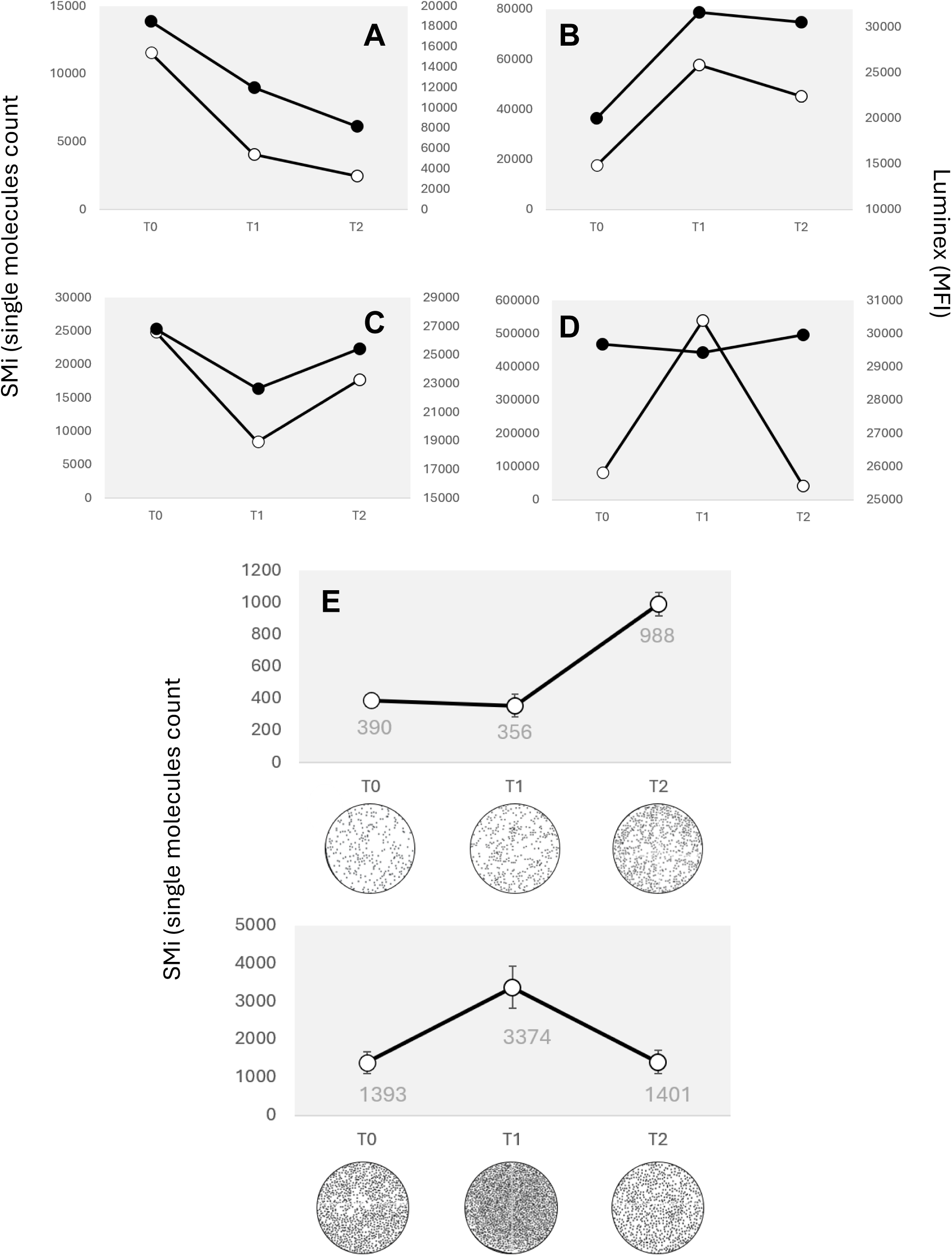
Timepoint measurements of human anti-NCP IgG in representative patients. (**5A – 5C**) Anti-NCP IgG was measured using the anti-NC Ig CoVAb assay (white circles) or Luminex xMAP assay (black circles). In both tests patients in these panels follow a similar trend at the three time points. (**5D**) shows where the Luminex assay saturates at ∼30,000 MFI and only the SMi test can discriminate between measurements at the different time points (**5E**). Representative examples of data with the corresponding single molecule images shown below. Mean ± SD, *n* = 3. T = 0, T = 6 and T = 12 months.

A concurrent rise in anti-Omicron RBD IgG and anti-Spike IgG was used to corroborate infection status, although this was found to be insensitive and was observed in only three of five participants identified by increased anti-N titres (**Figure 6**).

**Figure 6.**
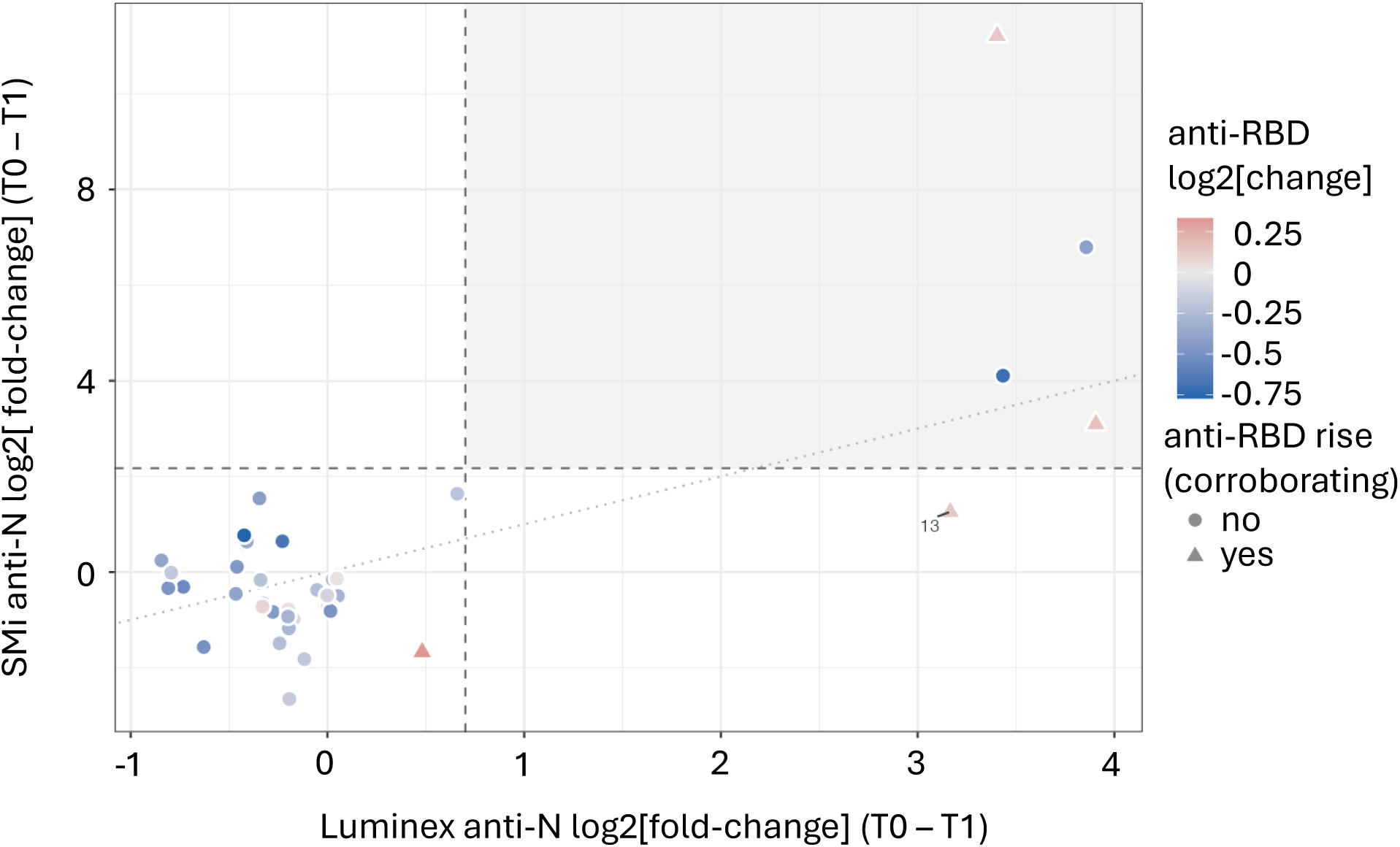
Comparison of ability of assay platforms to detect and classify likely SARS-CoV-2 infections. Individual points illustrate agreement between log2 fold-change of anti-N IgG antibodies in participant serum in the T0 - T1 window across both assays. Dashed orthogonal lines indicate derived thresholds of positivity, while angled dotted line depicts line of identity. Points are coloured according to fold change in anti-Omicron RBD IgG across the same period, with shapes identifying concordance between changes in anti-N and anti-RBD IgG levels.

With the chosen criterion, all samples tested in this study were seropositive, and the seronegative cutoff did not identify new infections during the study window. For 17.6% (*n* = 23) of serum samples the Luminex signal saturated, limiting the capacity of this assay to detect infections through increasing serum IgG (**Figure 4**).

These data show that both the Luminex and SMi assays similarly classified the immune status of patients.

## DISCUSSION

Accurate and reliable determination of prior exposure to pathogens is a key component of tracking and managing outbreak settings, including establishing baseline seroprevalence of a population to understand background exposure, cross-reactive humoral responses, efficacy of intervention, and waned memory responses^21,22^. Prompt and appropriate public health responses depend on accurate diagnostics and calls for innovations in this field are frequent amongst key international bodies^23^.

In this study we present a comparative analysis of the novel SMi assay versus a widely used Luminex assay to detect human anti-N IgG as a surrogate marker of prior infection. During the early development phase of this assay a monoclonal antibody was used to observe the concentration-dependence of the measured signals and saturated at 130,091 counts. Based on receptor occupancy it might be expected that the measurements of the WHO standards and patient samples would saturate at a similar level but instead yielded counts of 706,893 and 643,767 counts respectively. This apparent discrepancy most likely reflects that the monoclonal antibody targets a single epitope while serum samples contain polyclonal antibodies target multiple binding sites.

Analysis of the WHO International Standard reference panel demonstrated that SMi’s anti-N Ig assay has a linear detection range of over 4.0 logs (0.008 - 76 BAU ml^-1^; **Figure 2B**; 3.7 logs if LLOQ is used), compared to the Luminex assay which saturated at ∼30,000 MFI, limiting its linear range to 1.8 logs (0.011 – 0.76 BAU mL^-1^; 1.5 logs if LLOQ is used).

In our investigation we also characterised antibody levels in 44 fully vaccinated individuals over 12 months at three time points. Analysis of these 132 serum samples revealed the Luminex anti-N assay signal saturated in at least 17.6% of the patient samples, impacting quantification (**Figure 3**). In contrast, all the serum samples screened using the SMi anti-N Ig assay were below (max = 643,767 counts) the upper threshold that was measured with WHO standards (max = 706,893 counts) and were therefore within the quantifiable range of the assay. The performance of the Luminex assay was consistent with published reports and with this technology losing its linearity above 30,000 MFI^24–26^. This study clearly demonstrates that the SMi anti-N Ig assay affords end-users distinct performance advantages with increased dynamic range and upper detection limits compared to the Luminex assay used here. Both assays tested here exceeded the analytical limits of detection reported for other commercial approaches (**Table 1**).

**Table 1.**
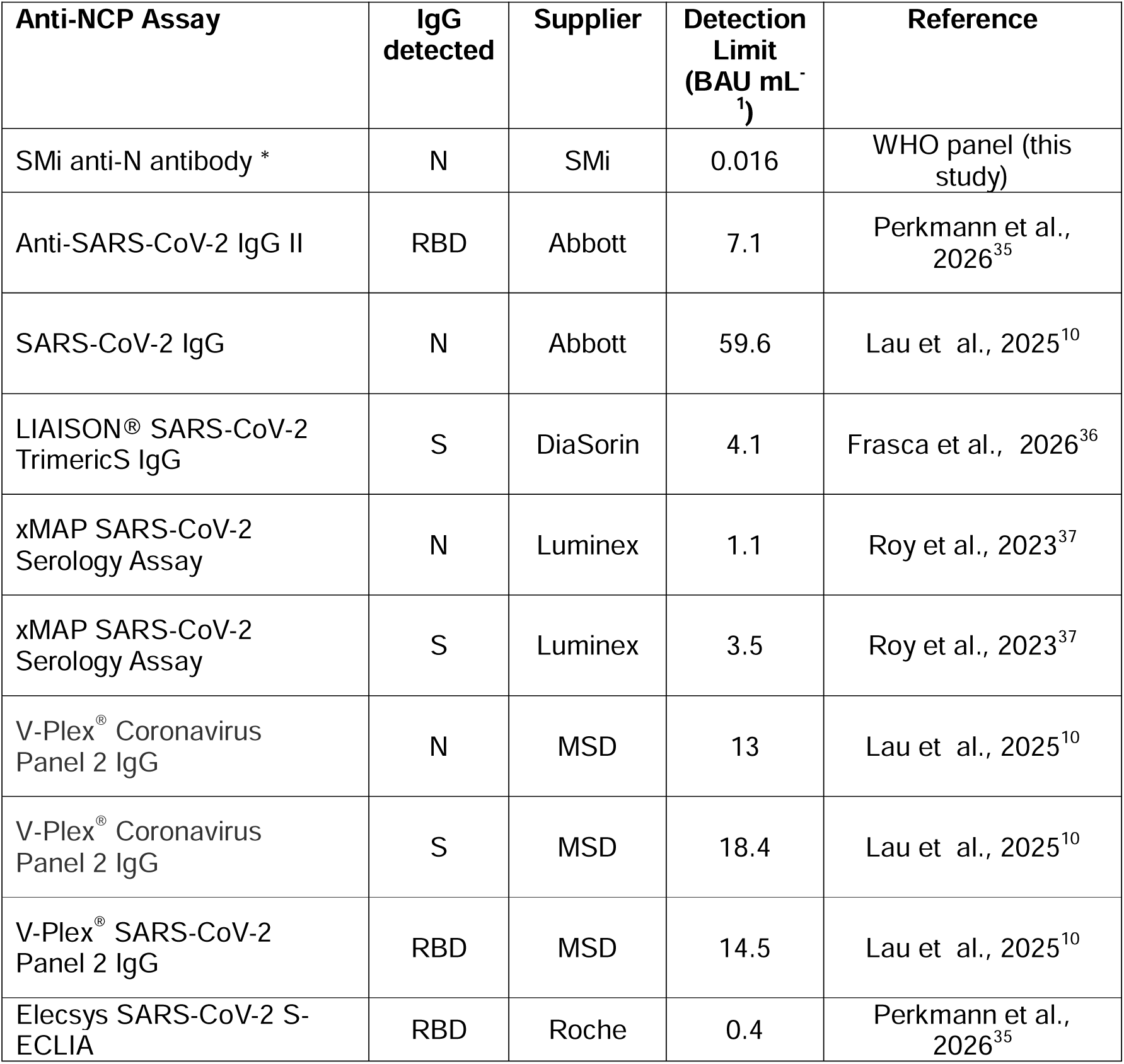

| **Anti-NCP Assay** | **IgG detected** | **Supplier** | **Detection Limit (BAU mL<sup>-1</sup>)** | **Reference** |
|---|---|---|---|---|
| SMi anti-N antibody * | N | SMi | 0.016 | WHO panel (this study) |
| Anti-SARS-CoV-2 IgG II | RBD | Abbott | 7.1 | Perkmann et al., 2026<sup>35</sup> |
| SARS-CoV-2 IgG | N | Abbott | 59.6 | Lau et al., 2025<sup>10</sup> |
| LIAISON® SARS-CoV-2 TrimericS IgG | S | DiaSorin | 4.1 | Frasca et al., 2026<sup>36</sup> |
| xMAP SARS-CoV-2 Serology Assay | N | Luminex | 1.1 | Roy et al., 2023<sup>37</sup> |
| xMAP SARS-CoV-2 Serology Assay | S | Luminex | 3.5 | Roy et al., 2023<sup>37</sup> |
| V-Plex<sup>®</sup> Coronavirus Panel 2 IgG | N | MSD | 13 | Lau et al., 2025<sup>10</sup> |
| V-Plex<sup>®</sup> Coronavirus Panel 2 IgG | S | MSD | 18.4 | Lau et al., 2025<sup>10</sup> |
| V-Plex<sup>®</sup> SARS-CoV-2 Panel 2 IgG | RBD | MSD | 14.5 | Lau et al., 2025<sup>10</sup> |
| Elecsys SARS-CoV-2 S-ECLIA | RBD | Roche | 0.4 | Perkmann et al., 2026<sup>35</sup> |

The data also demonstrates that a proportion of the COVID-19 vaccinated cohort were responding to on-going or prior infections and that the scored immune status of individuals with break through infections varied considerably. Considering the wider immunological response, highly sensitive anti-N tests can also be used to detect and track specific antibody isotypes to help unravel differences between adaptive and more localised immune responses. For example, IgM and IgA are only expressed for a maximum of a month after a SARS-CoV-2 infection, while IgG antibodies can persist for up to six months^27–29^. Multiplex analysis of different isotypes would maximise diagnostic sensitivity and reduce false negatives due to varying antibody lifespans^30^. Furthermore, anti-N antibodies tend to wane rapidly (often dropping below detectable limits within a few months) while anti-S antibodies remain stable for longer, potentially skewing analytical results where the response to a single antigen is tested^30^. Tracking immunological responses to both nucleocapsid and spike also informs if a patient has neutralizing protection against the spike protein alongside evidence of systemic viral replication^31^. The possibility of detecting and quantifying both these signals, simultaneously in the same sample, exists on both technologies tested here, although data from SMi’s platform suggest that a wider dynamic range and improved sensitivity might be achieved.

Assay development on SMi’s platform was rapid, with < 24 hrs between receiving materials and having an operational assay to assess. Coupled with automated imaging, analysis and high throughput, this makes the development and validation of new assays a relatively simple and rapid task. Direct visualisation does not require enzymatic or genetic amplification steps, and instead the approach utilises direct single molecule imaging of analytes captured on the surface of a microarray. In the current study three spots in the microarray were used to detect the same analyte, and instrument controls were run alongside. These spots, and others in the much larger microarray, contain a unique tag. It is therefore possible to create multiplexed assays by using the same method as was used here in single plex. Such multiplexing would allow high throughput and rapid screening for exposure to a range of pathogens across diverse settings. Furthermore some pathogen or vaccine exposures elicit diverse antibody responses to a range of antigens, for example smallpox virus vaccines such as MVA-BN now used to protect against mpox^32^. The multiplex approach could offer the capability of simultaneously evaluating multiple antigens to aid studies on mpox immunity in the context of the current mpox global epidemic affecting northern and southern hemispheres^33,34^.

## Acknowledgments

This study was supported by Wellcome (WT108082AIA), Bill & Melinda Gates Foundation, Cambridge Biomedical Research Centre (NIHR203312) and Addenbrooke’s Charitable Trust (ACT), as well as the Hong Kong Jockey Club Global Health Institute (HKJCGHI), Hong Kong Special Administrative Region, China. The views expressed are those of the authors and not necessarily those of the NIHR or the Department of Health and Social Care.

## Abbreviations

LOD: Limit of Detection
LOQ: Limit of Quantification
LLOQ: Lower Limit of Quantification
LOB: Limit of Blank

