## Supplemental Tables for "Longitudinal tracking of SARS-CoV-2 seroconversion in a patient cohort with a new single molecule quantification technology"

| Characteristic | **Overall**<br>N = 43[1] | **BNT162b2**<br>N = 27[1] | **ChAdOx1 nCoV-19**<br>N = 16[1] |
| --- | --- | --- | --- |
| **Demographics & Vaccination History** | | | |
| Age, years — median (IQR) | 85 (75–88) | 87 (85–89) | 75 (71–79) |
| Female sex — no. (%) | 17 (40%) | 10 (37%) | 7 (44%) |
| Total number of SARS-CoV-2 vaccine doses received — no. (%) | | | |
| 7 | 3 (7.0%) | 0 (0%) | 3 (19%) |
| 8 | 6 (14%) | 3 (11%) | 3 (19%) |
| 9 | 1 (2.3%) | 0 (0%) | 1 (6.3%) |
| 10 | 6 (14%) | 4 (15%) | 2 (13%) |
| 11 | 27 (63%) | 20 (74%) | 7 (44%) |
| **Time between events, days — median (IQR)** | | | |
| Spring vaccination to post-vaccination peak sample (T0) | 35 (33–40) | 34 (33–36) | 40 (35–43) |
| Post-vaccination peak sample to pre-autumn vaccination sample (T0-T1) | 133 (121–147) | 133 (119–145) | 136 (123–154) |
| Pre-autumn vaccination sample (T1) to autumn vaccination | 12 (6–18) | 12 (5–21) | 13 (8–16) |
| Autumn vaccination to post-vaccination peak sample (T2) | 33 (31–36) | 33 (30–36) | 34 (32–36) |
| Spring to autumn vaccination interval | 182 (174–190) | 176 (170–190) | 186 (179–194) |

[1] Median (Q1–Q3); n (%)

**Supplementary Table 1:**
Cohort characteristics stratified by primary SARS-CoV-2 vaccine series.

| Condition | Examples | n (%) |
| --- | --- | --- |
| Cancer/malignancy | Prostate, bladder, basal cell carcinoma | 3 (6.7%) |
| Auto-immune | Rheumatoid arthritis, primary sclerosing cholangitis, ulcerative colitis inflammatory bowel disease | 6 (13.6%) |
| Immune suppressive medications | Methotrexate, corticosteroids | 2 (4.5%) |
| Other chronic diseases | Hypertension, asthma, type 2 diabetes, atrial fibrillation, coronary artery disease, hypothyroidism, bronchiectasis | 32 (72.7%) |

**Supplementary Table 2:**
Background comorbid medical conditions of study cohort.
